# Lipid Transfer Proteins Couple Nuclear Phosphoinositide Signaling to PARP1-Mediated DNA Repair

**DOI:** 10.64898/2026.12.07.772025

**Authors:** Poorwa Awasthi, Mo Chen, Noah Carrillo, Xiangqin Chen, Colin Sterling, Meng S. Choy, Wolfgang Peti, Vincent L. Cryns, Richard A. Anderson

**Affiliations:** Carbone Cancer Center, School of Medicine and Public Health, University of Wisconsin-Madison, 1111 Highland Avenue, Madison, WI 53705, USA; Department of Medicine, School of Medicine and Public Health, University of Wisconsin-Madison, 1111 Highland Avenue, Madison, WI 53705, USA; Department of Molecular Biology and Biophysics, University of Connecticut Health Center, Farmington, CT 06030, USA

**Author notes:** These authors contributed equally (Poorwa Awasthi, Mo Chen). These authors contributed equally (Vincent L. Cryns, Richard A. Anderson).

## Abstract

Nuclear phosphoinositides (PIP_n_s) have emerged as critical regulators of stress signaling pathways. Phosphatidylinositol transfer proteins (PITPs) were identified as upstream regulators of nuclear PIP_n_ signaling. Here, we reveal a network between nuclear PIP_n_s and the DNA damage response (DDR) and show that nuclear PIP_n_s regulate DNA damage repair, signaling, generation of γH2AX and PARylation through linkages to multiple nuclear proteins as putative posttranslational modifications. We show that PITPs regulate a signaling axis that links PIP_n_s to poly ADP-ribose polymerase 1 (PARP1) activation during genotoxic stress. PITPs generate nuclear PIP_n_s that promote formation of PARP1-PIP_n_ complexes, enabling PARP1 activation, and robust response to cisplatin-induced DNA damage. PIP_n_s regulates PARP1 Ku70/80 PARylation and the DNA-PK repair complex, selectively promoting DNA-PK signaling while sparing ATM and ATR activation. Together, these findings uncover a PITP-dependent PARP-PIP_n_ signaling axis that integrates nuclear PIP_n_ lipids with DNA repair. This work establishes nuclear PIP_n_s as essential regulators of PARP1 function and DNA-PK-mediated repair. Remarkably, PARP1 is not only linked to PIP_n_s but also binds free PIP_n_s and phosphatidylcholine with high affinity but PIP_n_s selectively regulate PARP1 activity. These results have direct novel implications for therapeutic targeting of PARP1 and the DNA damage responses in cancer.

**Graphical Abstract:** 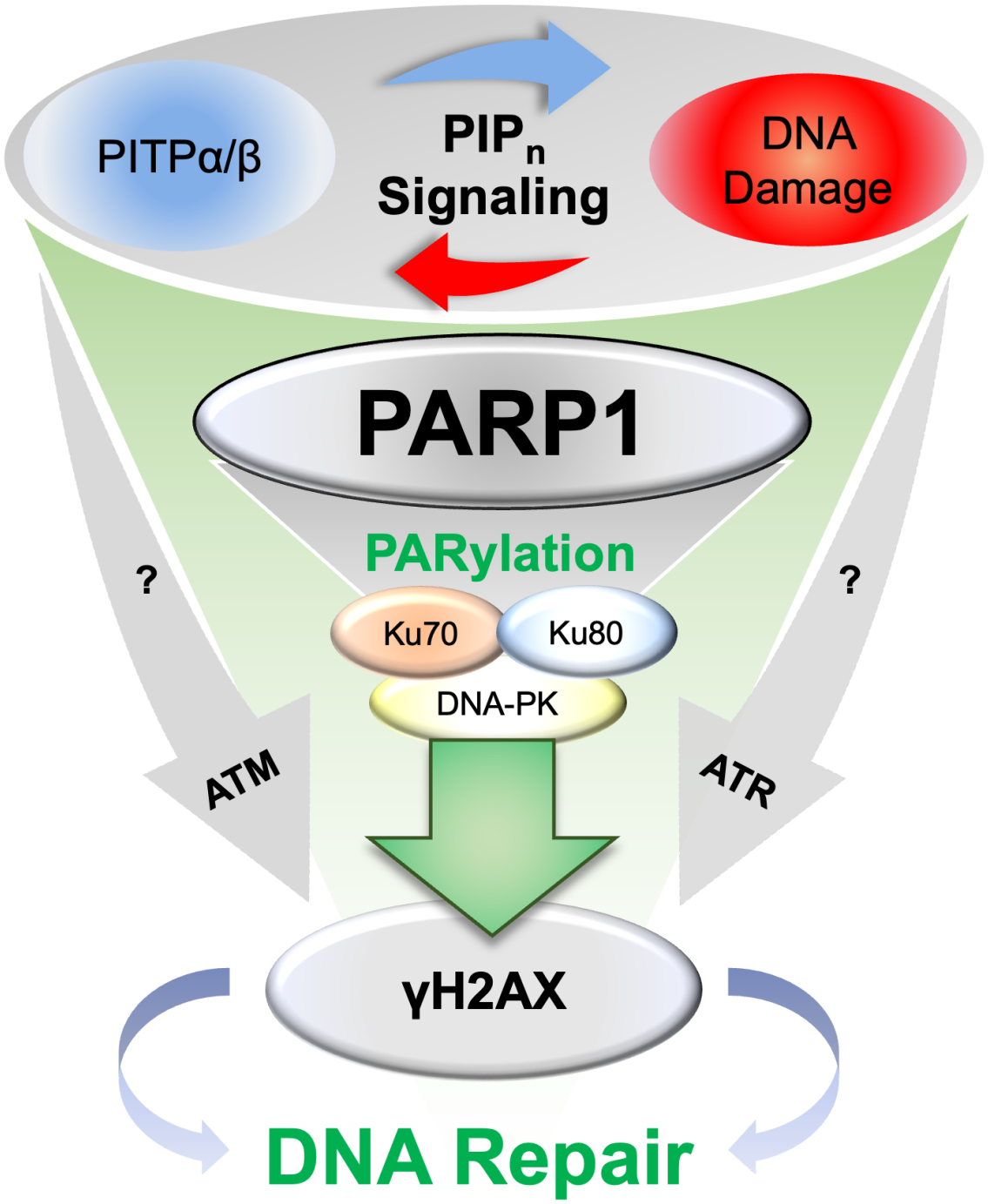

## Introduction

Nuclear phosphoinositides (PIP_n_s) represent a distinct and autonomous lipid signaling pool that is functionally and spatially distinct from cytoplasmic PIP_n_ pools (1–4). Their functionality is supported by nuclear lipid kinases, phosphatases, and phospholipases that locally synthesize and regulate these lipids (5–7). In response to genotoxic stress, such as chemotherapy or other DNA-damaging agents, nuclear PIP_n_ species are rapidly and specifically remodeled within the nucleus, beyond the changes reflected in cytoplasmic signaling, highlighting their potential as early and localized regulators of the DNA damage response (5, 8–10). These nuclear lipids largely exert their regulation through direct interactions with protein effectors, thereby modulating chromatin structure, transcriptional machinery, and nuclear organization to regulate gene expression (11–14). In addition, nuclear PIP_n_s like PI4P, PI4,5P_2_, PI3,4,5P_3_ influence RNA processing events including splicing and polyadenylation and contribute to the control of cell cycle progression by integrating stress signals (15–20). Collectively, this establishes nuclear PI signaling as a centralized regulatory system that coordinates multiple genome-associated processes, though the breadth of their impact and regulatory components is only recently emerging.

Phosphatidylinositol transfer proteins (PITPs) are a family of lipid-binding proteins that play key roles in regulation of PIP_n_ signaling by extracting phosphatidylinositol (PI) from membranes and shuttling the PI between intracellular compartments and then exchanging it for phosphatidylcholine (PC), thereby facilitating the localized synthesis of phosphorylated PI species that act as signaling molecules (21–23). Class I PITPs (PITPα and PITPβ), the most well-characterized members of this family, are ubiquitously expressed soluble proteins that shuttle PI between membranes and couple PI delivery to generation of PIP_n_ messengers. Emerging evidence demonstrates that PITPα/β have regulatory functions beyond classical membrane-associated signaling. We have shown that PITPα/β control non-membranous PIP_n_ pools within the nucleus, highlighting their expansive role in PIP_n_ signaling (19, 22, 24–26). We have shown that PITPα and PITPβ interact with target proteins and supply the PI for the formation of protein-PIP_n_ linked complexes in membrane-free nuclear compartments(26, 27). This was exemplified by PITPα/β that bind p53 leading to the formation of p53-PIP_n_ complexes that activate nuclear Akt signaling (27, 28). The discovery of protein-linked PIP_n_ complexes extends beyond p53, as multiple nuclear proteins have been shown to linked with PIP_n_s, including DNA repair proteins (4, 19, 29, 30).

Eukaryotic cells have evolved a multilayered DNA damage response (DDR) network that coordinates damage sensing, signal transduction, cell-cycle checkpoint activation, and DNA repair to survive exogenous and endogenous DNA damage (31). Central to this network is Poly(ADP-ribose) Polymerase 1 (PARP1), an abundant nuclear enzyme that functions as one of the earliest and most sensitive sensors of DNA strand breaks (32). PARP1 is a member of the PARP superfamily, encoded by the *PARP1* gene and characterized by a highly conserved catalytic domain responsible for the synthesis of Poly(ADP-ribose) (PAR) chains. Upon recognition of single-strand breaks (SSBs) or double-strand breaks (DSBs) in DNA, PARP1 catalyzes the transfer of ADP-ribose units onto target proteins such as histones, DNA repair factors, and PARP1 itself, in a process known as PARylation. This post-translational modification serves as an early alarm signal, orchestrating the rapid recruitment of repair scaffolds and chromatin remodeling factors to sites of DNA damage within seconds of lesion formation. PARP1 activation precedes the recruitment of both the MRN (MRE11–RAD50–NBS1) and Ku complexes, which were previously considered the primary DSB sensors (33). PARP1 covalently attaches ADP-ribose chains to DNA repair proteins via PARylation, among which the Ku proteins (Ku70 and Ku80) can also bind to these PAR chains to respond to DNA damages (34, 35). Nevertheless, how PARP1 and nuclear PIP_n_s signaling collectively regulate DNA repair remains poorly understood.

Proteomic approaches have revealed that the nuclear PIP_n_ interactome is enriched in DNA repair proteins (36–39) while a recent proteome of PIP_n_-linked proteins, the PIPylome, has also demonstrated that PI4,5P₂ is linked to many overlapping protein targets including p53 (26). These results indicate that the nuclear PI4,5P_2_ signaling could impact DNA repair proteins activities, including PARP1, Ku70/80, and the catalytic subunit of DNA dependent protein kinase(DNA-PKcs), through direct binding and/or forming PIP_n_-protein linkages initiated by PITPs (26). In this study, we investigate the roles of PIP_n_s and PITPs in regulating DNA repair and DNA damage signaling via the regulation of PARP1 function, and their contributions to the DNA damage response.

## Material and Methods

### Cell culture, transfection, and lentivirus infection

Human embryonic kidney (HEK293FT) cells (#CRL-3216) and human cancer cell line MDA-MB-231 (#HTB-26) were purchased from ATCC. Cells were maintained in DMEM (#10-013-CV, Corning) supplemented with 10% fetal bovine serum (#SH30910.03, Hyclone) and 1% penicillin/streptomycin (#15140-122, Gibco) at 37 °C in a humidified 5% CO_2_ incubator. Cells were periodically tested for mycoplasma contamination, and mycoplasma-negative cells were used for all analyses. pCMV-PARP1-3xFlag-WT plasmid (#111575, Addgene) was transiently transfected into HEK293FT cells using Lipofectamine 2000 (#11668019) from ThermoFisher.

### Antibodies and reagents

Monoclonal antibodies against GAPDH (clone 0411, #sc-47724, Santa Cruz Biotechnology), PARP1 (#9532, cell signaling technology), Ku70 (#4588, Cell Signaling Technology), Ku80 (#2180, Cell Signaling Technology), DNA-PKcs (#38168, Cell Signaling Technology), pDNA-PKcs (#68716, Cell Signaling Technology), ATM (#ab199726, Abcam), pATM (#ab81292, Abcam), ATR (#13934, Cell Signaling Technology), pATR (#30632, Cell Signaling Technology), γH2AX (#9718, Cell Signaling Technology), vinculin (#13901, Cell Signaling Technology), polyclonal antibodies against PITPα (#16613-1-AP, Thermo Fisher), PITPβ (#ab127563, abcam), PITPNC1 (IF, #ab222078, abcam), PITPNC1 (WB, #NBP2-19842, Novus), poly/mono-ADP ribose (#89190 # Cell Signaling Technology) were used in this study. For conventional immunostaining and PLA analysis of PIP_n_s, anti-PI4P (#Z-P004), PI4,5P_2_ (#Z-P045), and PI3,4,5P_3_ (#Z-P345) antibodies were purchased from Echelon Biosciences. For immunoprecipitation, agarose-conjugated antibodies were purchased from Santa Cruz Biotechnology, including antibodies against PITPα/β (#sc-398050AC), HA-tag (#sc-7392AC), and Flag-tag (#sc-166355AC). For the knockdown (KD) experiments, the ON-TARGETplus siRNA SMARTpool with four siRNAs in combination against human p53 (#L-003329-00), PITPα (#L-018010-00), PITPβ (#L-006459-01), and PITPNC1 (#L-012476-02) were purchased from Dharmacon. Non-targeting siRNA (#D-001810-01, Dharmacon) was used as a control. The siRNAs were delivered to cells using the RNAiMAX reagent (#13778150, Thermo Fisher Scientific), and KD efficiency was assessed by immunoblotting. Cisplatin (#NC1706394, Fisher Scientific) was used to induce genotoxicity.

### Immunoprecipitation and immunoblotting

Cells were removed from the medium after the indicated treatment, washed three times with ice-cold PBS, and lysed in IP lysis buffer containing 1% Brij58, 150 mM NaCl, 20 mM HEPES, pH 7.4, 2 mM MgCl_2_, 2 mM CaCl_2_, 1 mM Na_3_VO_4_, 1 mM Na_2_MoO_4_ and 1× protease inhibitor cocktail (#11836153001, Roche). The cell lysates were then sonicated at 15% amplitude for 15 s. After sonication, the cell lysates were incubated at 4 °C with continuous rotation for 1 h and centrifuged at maximum speed for 10 min to collect the supernatant. The protein concentration in the supernatant was measured by the BCA kit (#23225, Thermo Fisher Scientific) according to the manufacturer’s instructions. Equal amounts of protein were used for further analysis. All antibodies were diluted at a 1:1000 ratio for immunoblotting unless otherwise indicated. For immunoprecipitation, 0.5-1 mg of protein was incubated with 20 µl of antibody-conjugated agarose (Santa Cruz Biotechnology) at 4 °C for 24 h. After washing three times with PBST (PBS with 0.1% Tween-20), the protein complex was eluted with SDS sample buffer and then boiled at 95 °C for 10 min. For immunoblotting, 5-20 µg of protein was loaded. For immunoblotting of immunoprecipitated complexes, horseradish peroxidase (HRP)-conjugated antibodies were used to avoid non-specific detection of immunoglobulin in the immunoprecipitated samples. Immunoblots were developed by Odyssey Imaging System (LI-COR Biosciences), and the intensity of protein bands was quantified using ImageJ. Blots were normalized to appropriate loading controls. Statistical analysis was performed in GraphPad using data from at least three independent experiments.

### Fluorescent IP-WB

Fluorescent IP-WB was performed as previously described with some modifications (40). Briefly, cells were lysed in a buffer containing 1% Brij58, 150 mM NaCl, 20 mM HEPES (pH 7.4), 2 mM MgCl_2_, 2 mM CaCl_2_, 1 mM Na_3_VO_4_, 1 mM Na_2_MoO_4,_ and protease inhibitors. For endogenous PARP1 IP, 0.5-1 mg of cell lysate was incubated with 20 µl anti-PARP1 (Santa Cruz Biotechnology). Normal immunoglobulin (IgG)-conjugated agarose was used as a negative control (#sc-2343, Santa Cruz Biotechnology). After washing 5 times with lysis buffer, the protein complex was eluted with SDS sample buffer. The sample was then heated at 98 °C for 5 min. For double fluorescent IP-WB to detect PARP1-PI4,5P_2_ complexes, anti-PARP1 rabbit monoclonal IgG at 1:2000 dilution and anti-PI4,5P_2_ mouse monoclonal IgM antibody (#Z-P045, Echelon Biosciences at 1:2000 dilution) were mixed in blocking buffer and incubated with the membrane at 4 °C overnight. For the secondary antibody incubation, goat anti-rabbit IgG antibody conjugated with IRDye 800CW fluorophore (#926-32211, LI-COR) and goat anti-mouse IgM antibody conjugated with IRDye 680RD fluorophore (#926-68180, LI-COR) at a 1:10000 dilution were mixed in blocking buffer with 0.01 % SDS and 0.1% Tween 20 and incubated with the membrane at room temperature for 2 h. Next, the membrane was washed with PBST three times (10 min for each wash). Images were captured on the Odyssey Fc Imaging System (LI-COR Biosciences) using the 700 and 800 nm wavelength channels simultaneously. The PARP1-associated PI4,5P_2_ complexes were visualized by overlapping the 700 and 800 nm channels.

### Protein Expression and Purification

PARP-1^wt^ (Plasmid from Vector Builder) was expressed in *Escherichia coli (E. coli)* strain BL21(DE3) (New England Biosciences). The cells were grown in LB medium induced with 200 µM isopropyl β-D-thiogalactopyranoside at 16 °C for 20 h. The cells were resuspended in 20 mM Hepes, pH 8.0, 500 mM NaCl, 0.5 mM Tris [2-carboxyethyl] phosphine (TCEP), 0.1% Nonidet P-40, 1 mM phenylmethylsulfonyl fluoride (and protease inhibitors), and lysed using a cell disrupter. Cell debris were pelleted for 2 h at 10,000*g*, and the supernatant was then rotated overnight with HisPur^TM^ Ni-NTA resin (#88221, Thermo Fisher Scientific), followed by passing through Poly-Prep® Chromatography Columns (7311550, Bio-Rad) pre-equilibrated in lysis buffer without Nonidet P-40. The column was washed in lysis buffer containing 20 mM imidazole and eluted with 400 mM imidazole. The proteins were then loaded onto a 5-ml HP heparin column (GE Healthcare). The heparin column was equilibrated in 50 mM Tris-HCl, pH 7.0, 150 mM NaCl, 0.1 mM TCEP, and 1 mM EDTA, and was eluted with a gradient from 150 mM to 1 M NaCl.

Flag-PARP1 (pCMV-PARP1-3xFlag-WT was a gift from Thomas Muir; Addgene #111575; (41)) was expressed in Expi293F cells (Thermo Scientific) at a ratio of 1 µg of DNA per mL of the final transfection culture volume. Transfection was performed using 200 mL of SMM 293-TII serum-free expression medium (Sino Biological) in a 2-liter flask according to the manufacturer’s protocol, in an incubator at 37 °C and 8.0% CO_2_ under shaking (125 rpm). On the day of transfection, the Expi293F cell density was adjusted to 2.5 × 10^6^ cells/mL. The plasmid DNA of PARP1 was diluted with 10 mL of Opti-MEM Reduced Serum Medium (Thermo Scientific). In a separate tube, 3x the amount of PEI (Polysciences) was diluted in 10 mL of Opti-MEM Reduce Serum Medium. The DNA and PEI mixtures were combined and incubated at room temperature for 10 min before being added to the cell culture. Valproic acid (2.2 mM final concentration, MilliporeSigma) was added to the cells 4 hours after transfection. The cells were harvested at 72 hours by centrifugation (2000 × g, 20 min, 4 °C), and the pellet (∼5 g) was stored at -80 °C.

Cells expressing PARP1 were lysed in ice-cold Lysis Buffer (25 mM Tris pH 8.0, 500 mM NaCl, 0.1% Triton X-100) supplemented with an EDTA-free protease inhibitor tablet (Thermo Scientific) and lysed by high-pressure homogenization (EmulsiFlex C3, Avestin). Lysate was clarified by centrifugation (42,000 × g, 45 min, 4 °C), and the supernatant was filtered through a 0.22 µm PES syringe filter unit (Millex-GP, Merck Millipore) before being incubated with 2 mL of Anti-Flag M2 beads (Sigma-Aldrich) overnight at 4 °C with rocking. Anti-Flag M2 beads were collected in a gravity column the next day, washed with ∼30 mL of ice-cold Wash Buffer (50 mM Tris pH 7.5, 150 mM NaCl, 1 mM TCEP), and proteins were eluted using 5 mL of 100 µg/mL 3xFlag peptide (MDYKDHDGDYKDHDIDYKDDDDK; Biomatik). The eluted proteins were further purified using Size Exclusion Chromatography (Superdex 200 10/300 GL, Cytiva) pre-equilibrated in SEC buffer (20 mM Tris pH 8.0, 150 mM NaCl, 1 mM TCEP). SEC fractions were pooled, concentrated, and stored at -80 °C.

### PARP1 activity assay

In this assay, the 5μM Flag-PARP1 or His-PARP1 recombinant protein was incubated in the presence or absence of duplex DNA and 100μM NAD^+^ for 5 min. Duplex DNA is formed by annealing complementary oligonucleotides (5 GGGTTGCGG CCGCTTGGG 3 and complement). To check the effect of PIP_n_, the indicated amount of lipids was added to the reaction at the start. The addition of protein loading dye stopped the reaction, and samples were incubated at 95 °C for 5 min, followed by SDS-PAGE and transfer to a PVDF membrane. PARP1 modification and ribosylation were checked by incubating the blot in poly/mono-ADP ribose (#89190, Cell Signaling Technology) followed by an HRP-tagged secondary antibody.

### *In vitro* binding assay

His-tagged PITPs were purchased from Abcam. Recombinant Flag-PARP1 protein was expressed in Expi293F cells. The binding assay was performed in PBST by incubating an increasing amount of His-tagged PITP with constant amounts of Flag-PARP1 in the presence of 20 μl of anti-Flag antibody-conjugated agarose at 4 °C overnight. The unbound proteins were then removed by washing with PBST three times, and the protein complex was subsequently eluted using SDS sample buffer. The sample was then heated to 98 °C for 5 min and analyzed by IB. Images were captured using the Chemi channel on the Odyssey Fc Imaging System (LI-COR Biosciences).

### Microscale thermophoresis (MST) assay

MST assay was used to calculate the binding affinities of purified recombinant proteins and phospholipids. Assay performed as described previously (42). Briefly, the target proteins were fluorescently labelled using Monolith Protein Labelling kit (#MO-L011, Nano Temper). Serial dilution of unlabeled protein or lipid ligand was performed in Tris-based MST buffer and mixed with a constant amount of fluorescently labeled protein prepared in MST buffer. The synthetic PIs for MST, including PC (#840053), PI diC8 (#P-008a), liver PI (#840042C), brain PI4,5P_2_ (#840046), PI4,5P_2_, and PI3,4,5P_3_ diC8 (#P-3916) were purchased from Echelon Biosciences and Avanti Research.

### Immunofluorescence

For immunofluorescence (IF) studies, cells were grown on coverslips coated with 0.2% gelatin (#G9391, MilliporeSigma), fixed with 4% paraformaldehyde (PFA) (#sc-281692, Santa Cruz Biotechnology) for 30 min at room temperature, and permeabilized with 0.1% Triton X-100 for 10 min. They were blocked with 3% BSA in PBS for 1 hour at room temperature. Next, cells were incubated with primary antibody at 4 °C overnight, then washed three times with PBS and incubated with fluorescently conjugated secondary antibodies for 1 hour at room temperature. Cells were then washed three times with PBS and mounted in Prolong^TM^ Glass Antifade Mountant with NucBlue™ Stain (#P36985, Thermo Fisher Scientific). Images were acquired using the 100X objective lens (N.A. 1.4 oil) of a Leica SP8 confocal microscope controlled by LASX software (Leica Microsystems). The mean fluorescent intensity of channels in each cell measured by LASX was used for quantification. ImageJ determined colocalization, and Pearson’s correlation coefficient (Pearson’s r) was used to quantify the degree of colocalization.

### Proximity ligation assay (PLA)

The PLA procedure was conducted as previously described (43). Briefly, cells were grown on glass coverslips. After fixation and permeabilization, cells were blocked before incubation with primary antibodies as described in Immunofluorescence. The cells were subsequently processed using the PLA kit (#DUO92101, MilliporeSigma) following the manufacturer’s instructions. The slides were then mounted with Duolink® In Situ Mounting Medium with DAPI (#DUO82040, MilliporeSigma). Punctate PLA foci were detected using a Leica SP8 confocal microscope and quantified by ImageJ analysis.

### [^3^H] myo-inositol Metabolic Labeling

The [^3^H] myo-inositol metabolic labeling was conducted as previously described (44). MDA-MB-231 cells were split and cultured in low-serum Opti-MEM (#31985070, Thermo) supplemented with 10% dialyzed FBS with a 10,000-mw cut-off (#F0392, MilliporeSigma) and 1% Pen/strep (#15140-122, Gibco). Cells were seeded to achieve ∼5% confluency after 24 h, after which either 1.322 μM (25 μCi/mL) of [^3^H] *myo*-inositol (#NET1156005MC, PerkinElmer) or unlabeled myo-inositol (#J60828.22, Thermo) was added to the media. Cells were incubated with the label for 72 h to allow [^3^H] *myo*-inositol to be incorporated into cellular metabolism. Cells were then lysed and PARP1 was immunoprecipitated before performing SDS-PAGE. SDS-PAGE samples were excised from the gel and dissolved in 30% H_2_O_2_ before liquid scintillation counting (LSC). Dissolved gel samples or resuspended protein samples were added to LSC vials with LSC cocktail (#6013319, PerkinElmer) before being processed by a PerkinElmer Tri-Carb 4910 TR liquid scintillation analyzer. Analysis and DPM calculation were automated using QuantaSmart software.

### Statistics and reproducibility

Two-sided paired t-tests and one-way ANOVA tests were used to determine pairwise significance unless indicated otherwise. *p* values 0.1234 (ns), 0.0332 (*), 0.0021 (**), 0.0002 (***). Although no power calculations were performed, sample sizes were determined based on previously published experiments that observed significant differences between groups. At least three independent experiments or biologically independent samples were used for statistical analysis, and the number of repeats is indicated in the figure legends.

## Results

### PITP-dependent nuclear PIP_n_ pools align with DNA damage signaling and facilitate DNA damage repair

Our recent work showed that in a PIP_n_-linked proteome (PIPylome) that PARP1, Ku70, Ku80, and DNA-PKcs were highly abundant (Fig. 1A, supplementary Fig. 1A) (26). Since this PIPylome is regulated by class I PITPs, PITPα and PITPβ, in normal and stress-induced conditions (24–26), we knocked down PITPα/β to explore their relevance in the DNA damage response. A comet assay was used to assess DNA repair efficiency in wild-type versus PITP-knockdown cells following cisplatin-induced damage. Significantly more damage was observed in the PITPα and PITPβ combined knockdown cells in comparison to cisplatin-treated wild-type cells, indicated by longer and more prevalent comet tails (Fig. 1B, C, D). Damage was also more severe in individual knockdown of PITPα and PITPβ in comparison wild type cells (Fig. 1B, C, D). We validated the knockdown phenotype in PITPα/β double-knockout cells, which also exhibited more DNA damage, with significantly longer comet tails compared to wild-type cells (supplementary Fig. 1B), consistent with the PITPα and PITPβ knockdown model.

**Figure 1.**
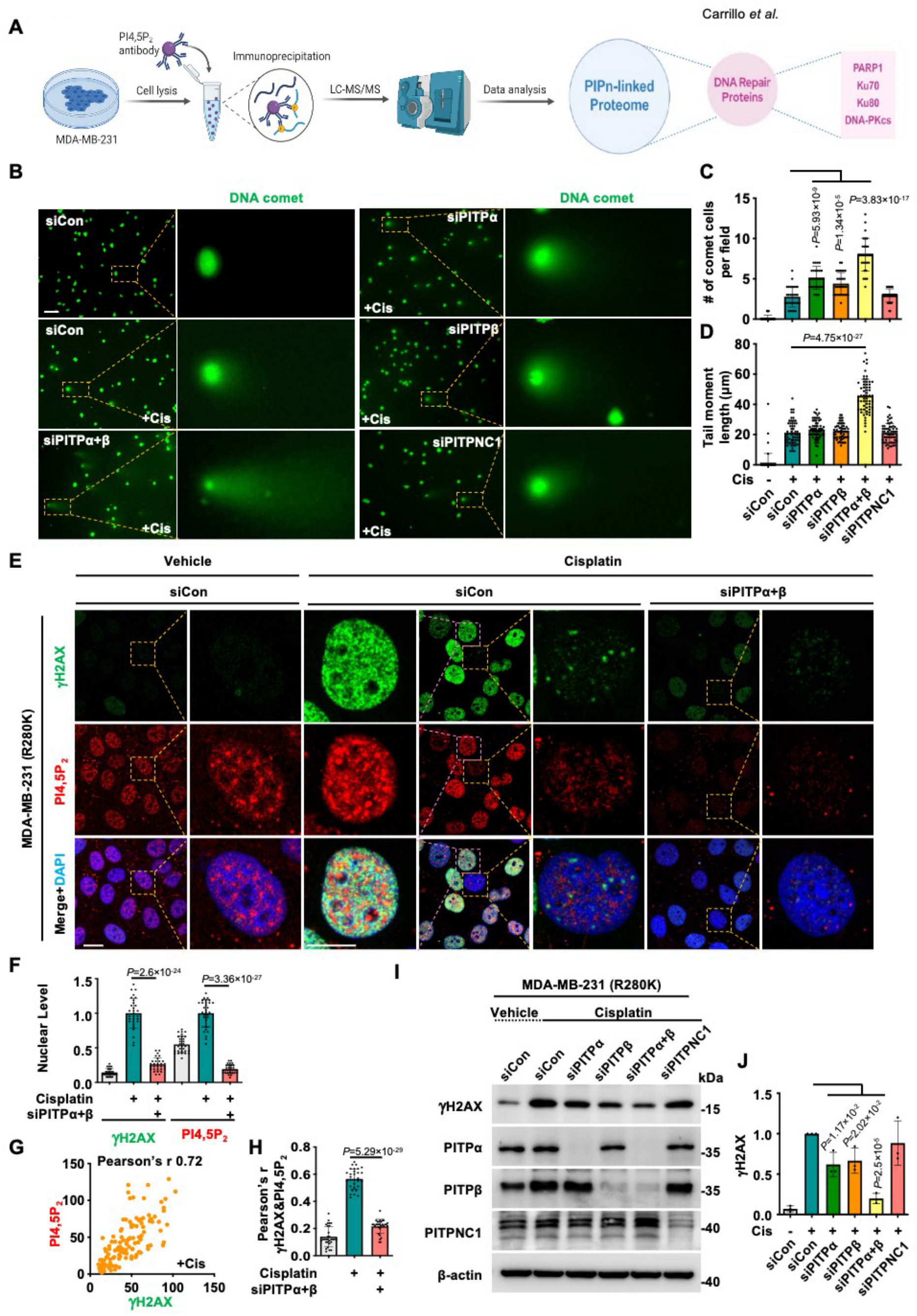
PITP-dependent Nuclear PIP_n_ Pools align with DNA Damage Signaling to facilitate DNA Repair. A. Schematic from Carrillo *et al.* for PI4,5P_2_ and PIPylome (4). IPed proteins were processed for LC-MS/MS analysis; data were analyzed, and significantly abundant DNA repair proteins are shown. B-D. Comet images of DNA detected by neutral single-cell gel electrophoresis 24 h post 30 µM cisplatin treatment of MDA-MB-231 cells (B). The number of cells with comets was counted, and the graph was plotted as shown in (C). Graph showing the tail length of a total of 100 individual comets from 3 independent experiments (D). *p* value as indicated in graph. E-H. The presence of γΗ2ΑΧ foci was monitored by immunofluorescence in vehicle- or cisplatin-treated PITP-proficient or deficient MDA-MB-231 cells. The nuclei were counterstained with DAPI (E). The graph shows the quantification from three biological replicates with indicated *p*-values (F). Co-localization between PI4,5P_2_ and γΗ2ΑΧ was also performed, and a graph was used to show the p-value (G, H). I, J. Wild-type or PITPα/β single- and double-knockdown MDA-MB-231 cells were vehicle-treated or treated with 30 µM cisplatin for 24 h. Whole-cell lysates were analyzed by Western blotting using the indicated antibodies. Representative blots were shown from three independent experiments (I). γH2AX was quantified as shown in (J), with the indicated *p-*values.

The γΗ2ΑΧ levels were then quantified, which are used as a proxy for DNA damage. The activation of Η2ΑΧ was greatly reduced in PITP-deficient cells when compared to wild-type cells when assessed by immunofluorescence (IF) staining (Fig. 1E, F, G, H). Moreover, knockdown of PITPs reduced nuclear PI4,5P_2_ levels, consistent with prior findings (4). We validated the reduced activation of γΗ2ΑΧ by immunoblotting of whole-cell lysates after cisplatin treatment and with consistent results (Fig. 1I, J). It is important to note that the generation of γΗ2ΑΧ is stochastic with some cells generating considerably less γΗ2ΑΧ, but in the PITP deficient cells there was consistent diminished PI4,5P_2_ and γΗ2ΑΧ levels. Together, these results indicate that PITPα and β regulate nuclear PI4,5P_2_ generation and diminishes DNA repair.

### Nuclear PIP_n_ pool associates with the DNA repair machinery

Since phosphatidylinositol 3-kinase-related kinases (PIKKs) ATM, ATR, and DNA-PKcs are known to phosphorylate H2AX and generate γΗ2ΑΧ upon DNA damage, we determined if ATM, ATR, and DNA-PKcs are involved in PITP-mediated activation of H2AX. We quantified the levels of phospho-ATM, phospho-ATR, and phospho-DNA-PKcs in PITP-proficient versus deficient cells in response to cisplatin treatment. Levels of pDNA-PKcs were significantly reduced in cisplatin-treated PITP knockdown cells when compared to PITP-proficient cells (Fig. 2A, supplementary Fig. 2D). Moreover, pATM and pATR levels were not significantly affected in cisplatin-treated PITP knockdown cells (Fig. 2A, supplementary Fig. 2B, 2C).

**Figure 2.**
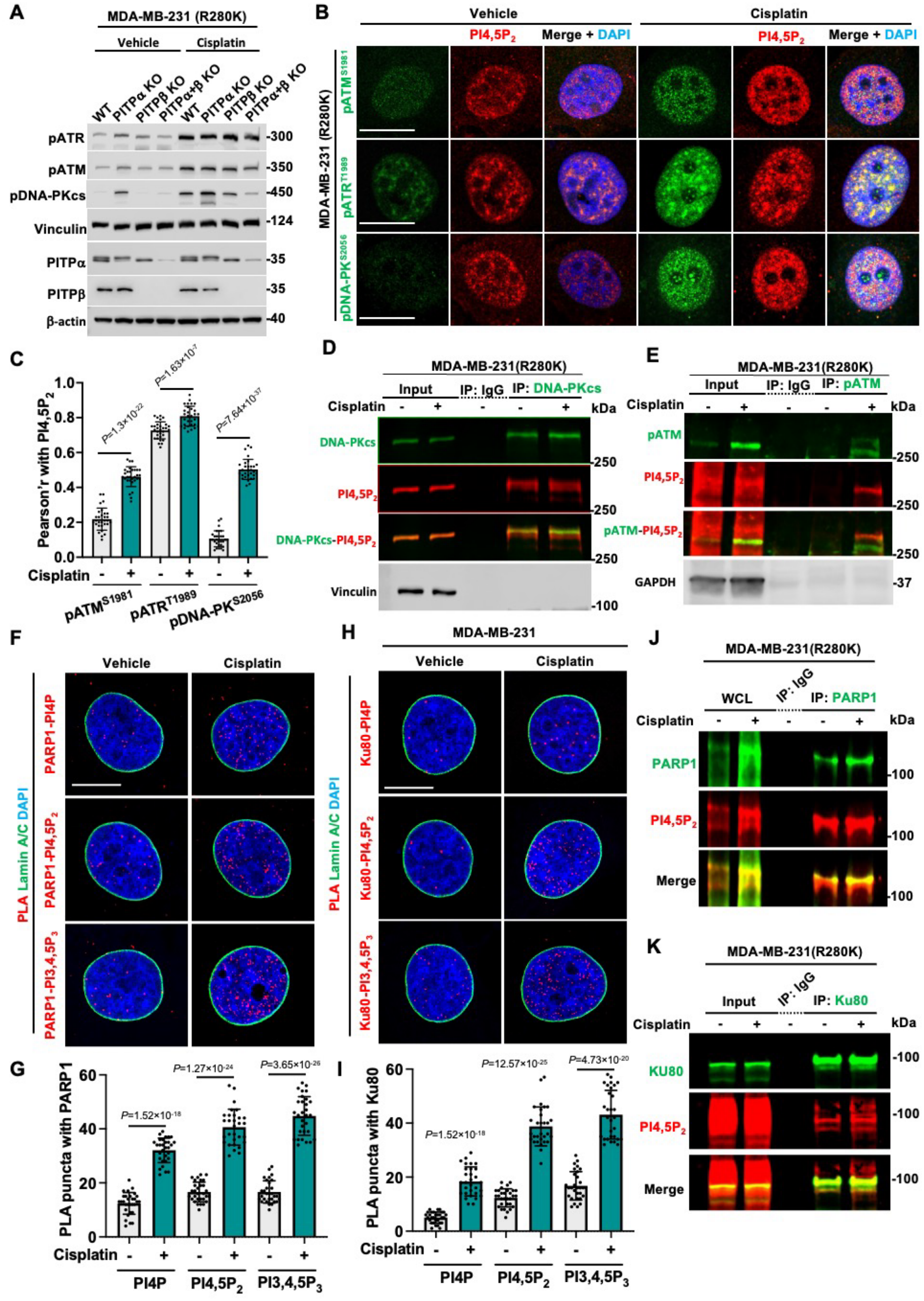
Nuclear PIP_n_ pool associates with the DNA repair machinery. A. Wild-type or PITPα/β single and double knockout MDA-MB-231 cells were vehicle-treated or treated with 30 µM cisplatin for 24 h. Whole-cell lysates were analyzed by western blotting using the indicated antibodies. Representative blots were shown from three independent experiments. B, C. MDA-MB-231 cells were treated with 30 µM cisplatin or vehicle for 24 h before being processed for co-IF staining against pATM^S1981^/pATR^T1989^/pDNA-PKcs^S2056^ and PI4,5P_2_. The nucleus was stained with DAPI (B). The nuclear protein and PI4,5P_2_ levels were quantified, and the co-localization coefficient was measured in ImageJ and plotted in (C), with indicated *p*-values. D. Endogenous DNA-PKcs was IPed from MDA-MB-231 cells, and fluorescent IB detected PI4,5P_2_. IgG was used as a negative control. Representative data from three independent experiments are shown. E. Endogenous pATM was IPed from MDA-MB-231 cells, and fluorescent IB detected PI4,5P_2_. IgG was used as a negative control. Representative data from three independent experiments are shown. F, G. PLA of PARP1-PI4P/PI4,5P_2_/PI3,4,5P_3_ in MDA-MB-231 cells treated with vehicle or 30 µM cisplatin for 24 h. The nuclei were counterstained with DAPI (F). The nuclear PARP1-PIP_n_ foci were quantified in the bar graph below. n=3, 10 cells from each independent experiment. *p*-value denotes a two-sided paired t-test (G). H, I. PLA of Ku80-PI4P/PI4,5P_2_/PI3,4,5P_3_ in MDA-MB-231 cells treated with vehicle or 30 µM cisplatin for 24 h. The nuclei were counterstained with DAPI (H). The nuclear PARP1-PIP_n_ foci were quantified below in the bar graph. n=3, 10 cells from each independent experiment. *p*-value denotes a two-sided paired t-test (I). J. Endogenous PARP1 was IPed from MDA-MB-231 cells, and fluorescent IB detected PI4,5P_2_. IgG was used as a negative control. Representative data from three independent experiments are shown. K. Endogenous Ku80 was IPed from MDA-MB-231 cells, and fluorescent IB detected PI4,5P_2_. IgG was used as a negative control. Representative data from three independent experiments are shown.

Previous studies suggested the significance of nuclear lipid signaling in the early DNA damage response (45, 46). To determine whether nuclear PIP_n_s play a role in late DNA damage signaling in response to chemotherapeutic agents, we induced cisplatin DNA damage and then nuclear PI4,5P_2_ was evaluated by immunofluorescence. This demonstrated that nuclear PI4,5P_2_ levels increased significantly in cisplatin-treated MDA-MB-231 cells (Fig. 1E, 2B). ATM, ATR, and DNA-PK are the major regulatory proteins involved in DNA damage and are phosphorylated upon activation. We co-stained cells for phosphorylated forms of these major DNA damage regulatory proteins and found that pATM, pATR, and pDNA-PK levels were increased after 24 h of cisplatin treatment. Interestingly, colocalization of these proteins with PI4,5P_2_ was also increased, suggesting that PI4,5P_2_ accumulates at sites of DNA repair activity (Fig. 2B, C). These results were validated by immunoprecipitation of ATM, pATM, and DNA-PKcs, and by western blot co-staining with antibodies specific for each protein and for PI4,5P_2_. Western blot results indicated an overlapping band for PI4,5P_2_-DNA-PKcs, PI4,5P_2_-pATM (Fig. 2D, E), and PI4,5P_2_-ATM indicating that these proteins are PIP_n_ linked (supplementary Fig. 2A) consistent with the PIPylome data (4).

PARP1 is a key component of the DNA damage and repair response and was identified in the PI4,5P_2_ PIPylome (supplementary Fig. 1A) (26); therefore, we assessed its interaction with PI4,5P_2_. Proximity ligation assay (PLA) results exhibited nuclear interactions between PARP1 and PI4,5P_2_, which increase upon cisplatin treatment (Fig. 2F, G). Moreover, PARP1 is linked with PI4P, PI4,5P_2_ and PI3,4,5P_3_ (Fig. 2F, G). PLA results were validated by immunoprecipitation of PARP1 and western blot co-staining with PARP1 and PI4,5P_2_ antibodies, which revealed stable PARP1-PI4,5P_2_ complexes that increased upon cisplatin treatment (Fig. 2J). Ku80, which was also present in the PI4,5P_2_ linked PIPylome (supplementary Fig. 1A), produced similar results (Fig. 2H, K). PLA and immunoprecipitation-western blot (IP-WB) of Ku80 with PI4,5P_2_ indicate that Ku80 also forms a complex with PI4,5P_2_ within cell nuclei (Fig. 2H, I, K). Together, these results demonstrate that major DNA damage regulator proteins such as ATM, ATR, and DNA-PKcs, as well as immediate DNA damage response proteins such as PARP1 and Ku80, are linked with nuclear PIP_n_s under physiological and genotoxic stress conditions.

### PITPα/β interact with DDR proteins

Given previous studies showing that PITPα/β are necessary for formation of protein-PIP_n_ complexes (19, 24–26), we investigated the interaction between PARP1 and PITPα/β via IP of PITPα/β or PARP1. These data demonstrated PARP1 and PITPα/β co-immunoprecipitated. Additionally, PITPα/β co-IP also retains Ku70, Ku80, and γH2AX indicating a complex with PITPα/β under physiological conditions, and these interactions are increased upon cisplatin treatment (Fig. 3A, B). The PITP-PARP1 interaction was validated by reverse IP with PARP1 antibody, which showed a consistent, stress-induced association with PITPα and PITPβ (Fig. 3E, F). PARP1 was known to interact with Ku70, Ku80, and γH2AX. Taken together, these data support the association of PITPα and PITPβ with PARP1 but not the closely related PITPNC1. We then performed PLA to check the more specific interaction between PARP1 and the class I PITPs. PLA results showed close interaction between PARP1 and PITPs, with a significant increase upon cisplatin treatment (Fig. 3C, D, and supplementary Fig. 3A).

**Figure 3.**
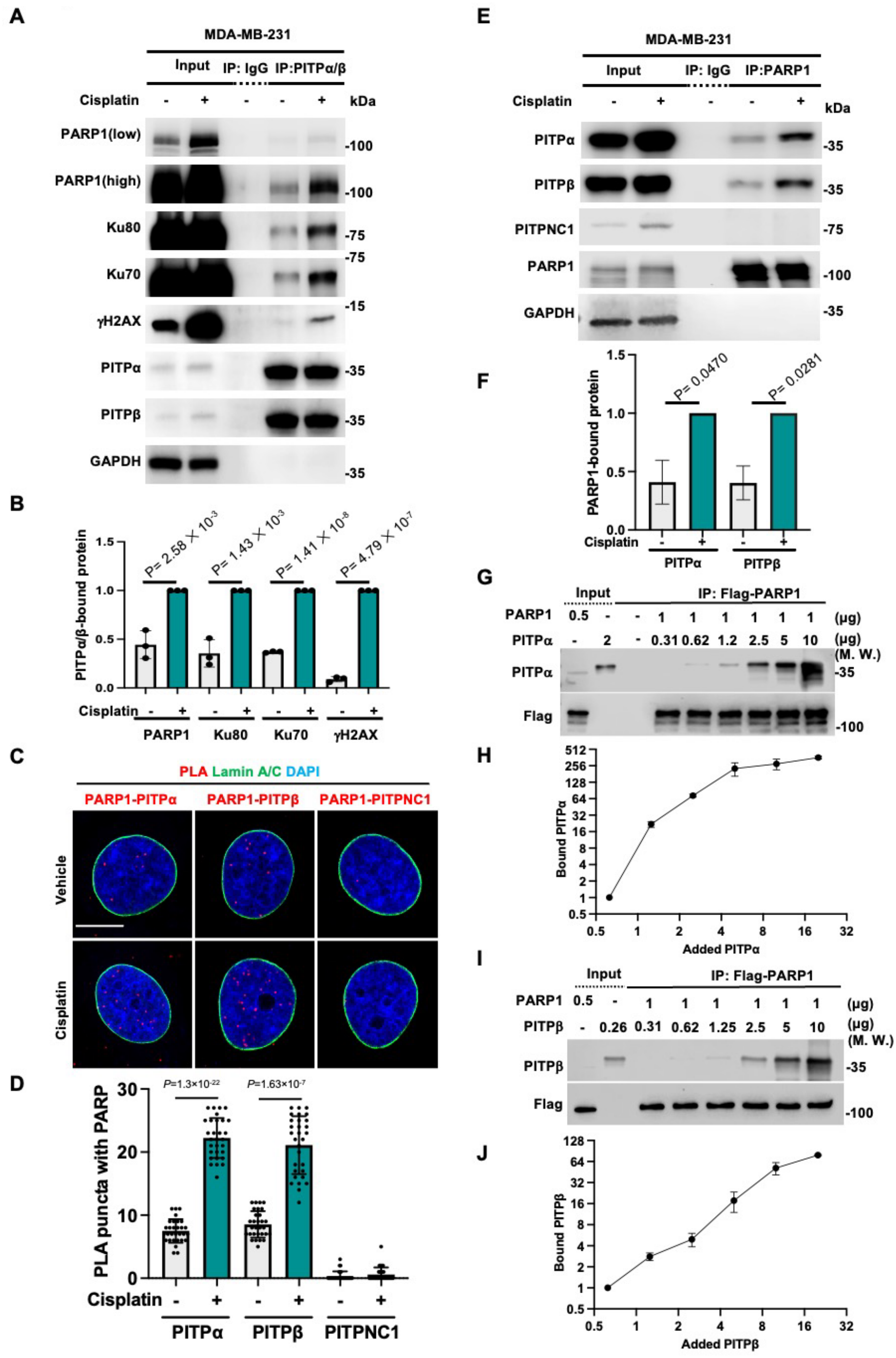
PITPα/β interact with DDR proteins. A, B. Endogenous PITPα/β was IPed from MDA-MB-231 cells, and interaction with DDR proteins was detected with the indicated antibodies. IgG was used as a negative control. Representative data from three independent experiments are shown in (a) and quantified with ImageJ in (b), with indicated *p*-values. C, D. PLA of PARP1 with PITPα, PITPβ, or PITPNC1 in MDA-MB-231 cells treated with vehicle or 30 µM cisplatin for 24 h (C). The nuclei were counterstained with DAPI. The nuclear PARP1-PITP foci were quantified in the bar graph below. n=3, 10 cells from each independent experiment. *p*-value denotes a two-sided paired t-test (D). E, F. Endogenous PARP1 was IPed from MDA-MB-231 cells, and interaction with DDR proteins was detected with the indicated antibodies. IgG was used as a negative control. Representative data from three independent experiments are shown in (E) and quantified with ImageJ in (F), with indicated *p*-values. G-J. *In vitro* binding of recombinant PARP1 and PITPα (G, H) and PARP1 and PITPβ (I, J). Anti-Flag antibody-conjugated agarose was incubated with constant PARP1 and increasing concentrations of PITPα or PITPβ proteins. FlagPARP1 was IPed, and proteins were analyzed by WB and quantified by ImageJ for PARP1 bound to PITPα and PITPβ. FlagPARP1 bound PITPα (H) and PITPβ (J) were shown in the graphs below; data are represented as the mean ± SD.

Moreover, PARP1 directly binds to PITPα and PITPβ with nanomolar affinity determined by microscale thermophoresis (MST) assay (Table 1). The binding affinity of E. coli expressed (not PIP_n_-linked) His-PARP1 with PITPα was 127.66 ± 20.30 nM, and with PITPβ was 32.53 ± 9.16 nM. However, the binding affinity of FLAG-PARP1, that is expressed and purified from HEK cells and is PIP_n_ linked, with PITPα was 12.10 ± 9.98 nM and with PITPβ was 21.8 ± 4.49 nM (Table 1). To further confirm the direct interaction between both proteins, we performed *in vitro* pull-down assays using recombinant proteins. FLAG-PARP1 was incubated with increasing amounts of His-PITPα and PITPβ and pulled down using an anti-FLAG antibody, followed by immunoblotting for both proteins. Results showed that PITPs bind directly to PARP1 (Fig. 3G, H, I, J). Together, these results demonstrate that PITPα and PITPβ interact with this key DNA damage response protein supporting their role in the PARP1-PIP_n_ linkage. The key is to determine if the PITPs regulate the PARP1 linkage to PIP_n_s.

**Table 1.** MST analysis of PARP1 and PITPs. The Interaction of recombinant fluorescently labelled His-PARP1 and Flag-PARP1 with PITPα and PITPβ was quantitated by MST assay.

| **Microscale thermophoresis (MST)** |  |  |
| **Binding Partner** | **Binding Affinity Kd with His-PARP1 (nM)** | **Binding Affinity Kd with Flag-PARP1(nM)** |
|---|---|---|
| His-PITPα | 127.66 ± 20.30 | 32.53 ± 9.16 |
| His-PITPβ | 12.10 ± 9.98 | 21.8 ± 4.49 |

### PARP1 linkage to PIP_n_s is regulated by PITPα/β

The PARP1-PI4,5P_2_ linkage in cells was quantified by PLA and this demonstrated a significant increase of the PARP1-PI4,5P_2_ complexes upon cisplatin treatment and that increase was dependent on PITPα/β as their knock down significantly diminishes these complexes (Fig. 4A-B). The PLA data was confirmed by immunoblotting the PARP1-PI4,5P_2_ and -PI3,4,5P_3_ complexes which were diminished by the knockdown of PITPα/β (Fig. 4C-F). Together, these results indicate that PITPs facilitate the linkage of PIP_n_ to PARP1 similar to p53 and Star-PAP (19, 27). To further confirm that these PARP1-PIP_n_ complexes contain linked inositol, we performed metabolic labeling of radioactive PIP_n_s precursor - [^3^H] *myo*-inositol in inositol-starved MDA-MB-231 cells and immunoprecipitated the endogenous PARP1 for liquid scintillation counting to measure the [^3^H] specific radioactivity, which is specifically incorporated into PI that then becomes PARP1-linked PIP_n_s (4, 19, 27, 47, 48). Peak [^3^H] radioactivity from the gel section containing PARP1-PI4,5P_2_ corresponded with recognized PARP1 band in a parallel immunoblot. (Fig. 4G, H). This indicates that PARP1 is PIP_n_-linked in a similar fashion to p53, Star-PAP, MDM2, YAP/TAZ, and Nrf2 (29, 42, 48, 49).

**Figure 4.**
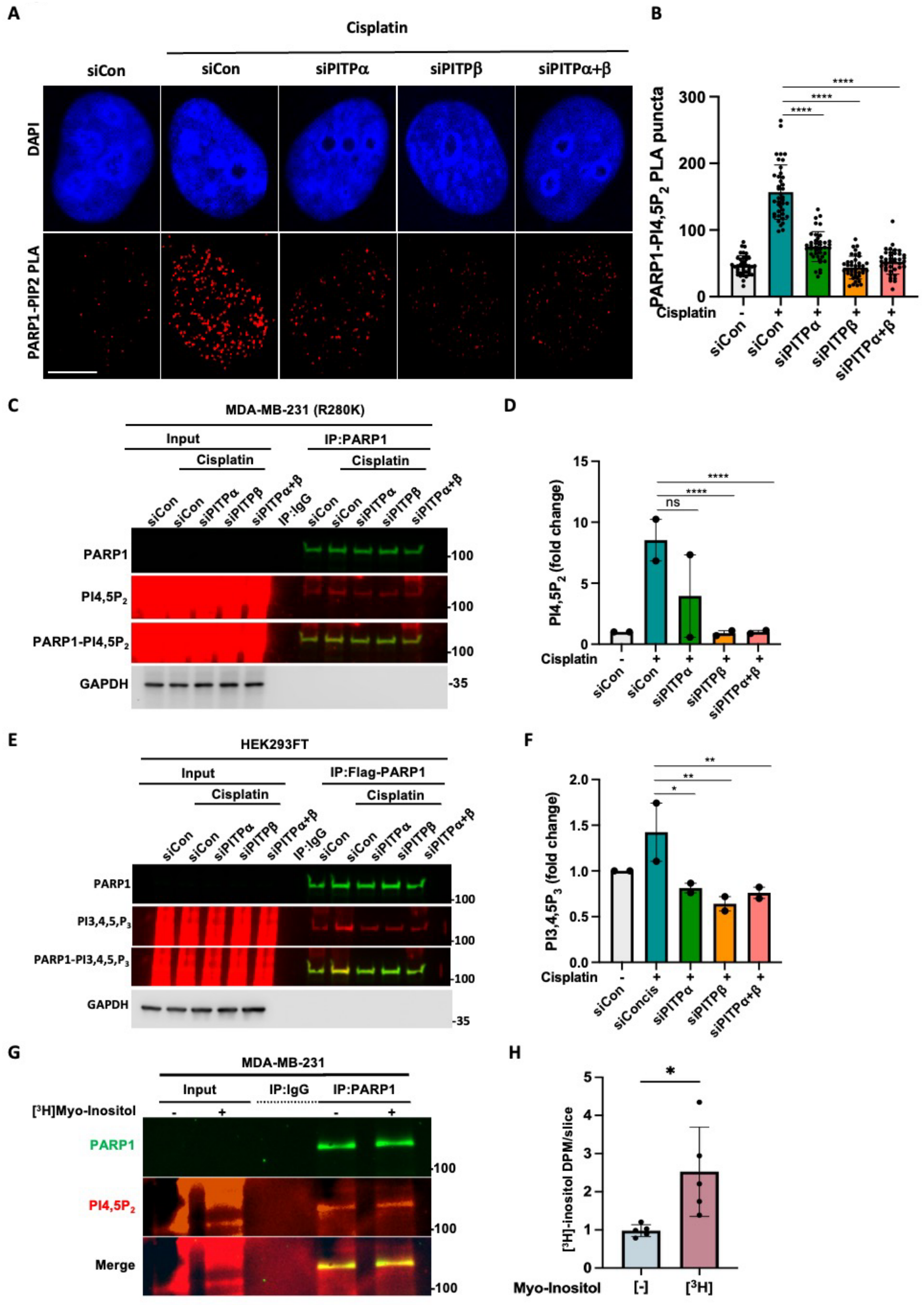
PITPα/β regulate PARP1 association with PIP_n_s. A, B. MDA-MB-231 cells were treated with control or PITPα/β siRNA oligos for 24 h and then treated with vehicle or 30 µM cisplatin for 24 h before being processed for PLA between PARP1 and PI4,5P_2_ (red). The nuclei were counterstained with DAPI (A). The nuclear PARP1-PI4,5P_2_ foci were quantified in the bar graph below. n=3, 30 cells from each independent experiment. *p*-value denotes a two-sided paired t-test (B). C, D. MDA-MB-231 cells were treated with control or PITPα/β siRNA oligos for 24 h and then treated with vehicle or 30 µM cisplatin for 24 h before being processed for IP. Endogenous PARP1 was IPed, and fluorescent IB detected PI4,5P_2_. IgG was used as a negative control. Representative data from three independent experiments are shown in (C) and quantified in the graph below (D). E, F. Flag-PARP1 was overexpressed in HEK293FT cells followed by PITPα/β knockdown with specific siRNA oligos for 24 h and then treated with vehicle or 30 µM cisplatin for 24 h before being processed for IP. Flag-PARP1 was IPed with anti-Flag antibody, and PI3,4,5P_3_ was detected by fluorescent IB. IgG was used as a negative control. Representative data from three independent experiments are shown in (E) and quantified in the graph below (F). G, H. MDA-MB-231 cells were cultured from low confluency in media containing [^3^H] myo-inositol or unlabeled myo-inositol. After 72 h of growth to confluency, cells were treated with 30 μM cisplatin or vehicle for 24 h, then processed for IP against PARP1. Fluorescent WB confirmed PARP1 and PI4,5P_2_ before SDS-PAGE resolved samples (G), and the gel lane was excised and sectioned. Gel sections were then dissolved and analyzed by liquid scintillation counting (LSC) (H). n=3 independent experiments; error bars denote SD; t-test; p<0.01*.

### PARP1 directly binds PIP_n_ and PC lipids

Previously, we have shown that proteins that are linked to PIP_n_s are also PIP_n_ lipid binding proteins; this is consistent as the linked PIP_n_ may internally/intramolecularly bind and regulate the PIP_n_ linked proteins (4, 10, 19, 27, 48, 50, 51). Indeed, PARP1 was also reported to bind to PIP_n_s(38). Here, we explored the direct binding affinity of PARP1 with different PIP_n_s lipids by MST (Table 2). MST results for PI4,5P_2_ with His-PARP1 and FLAG-PARP1 show a very high-affinity interaction. The binding affinity of His-PARP1 with brain PI4,5P_2_ is 11.70 ± 1.61 nM, and with synthetic PI3,4,5P_3_ is 22.26 ± 1.26 nM. Whereas the binding affinity of FLAG-PARP1 with brain PI4,5P_2_ is 2.83 ± 1.36 nM, and with synthetic PI3,4,5P_3_ is 1.58 ± 0.37 nM (Table 2). Binding affinity for PI4,5P_2_ and PI3,4,5P_3_ was even higher with mammalian-expressed FLAG-PARP1 in comparison to E. coli-expressed His-PARP1. We also assessed PARP1 binding to phosphatidylcholine (PC) and phosphatidylinositol (PI) and found high affinity for both lipids (Table 2). The binding affinity of His-PARP1 with PC is 5.25 ± 6.59 nM and that of FLAG-PARP1 6.47 ± 2.42 nM. The binding affinity of His-PARP1 with PI is 48.8 ± 9.09 nM and that of FLAG-PARP1 13.3 ± 1.32 nM. The data indicate that PARP1 is both PIP_n_ linked and binds PIP_n_ consistent with other PIP_n_-linked proteins (4, 10, 19, 27, 48, 50, 52). Remarkably, PARP1 also binds both PIP_n_s and PC similar to the PITPs (23). The key is to determine if the PITPs and the PIP_n_s and/or PC regulates PARP1 activity.

**Table 2.** MST analysis of PARP1 and phospholipids. The Interaction of recombinant fluorescently labelled His-PARP1 and Flag-PARP1 with different phospholipids was quantitated by MST assay.

| **Microscale thermophoresis (MST)** |  |  |
| **Binding Partner** | **Binding Affinity Kd with His-PARP1 (nM)** | **Binding Affinity Kd with Flag-PARP1(nM)** |
|---|---|---|
| PC | 5.25 ± 6.59 | 6.47 ± 2.42 |
| C8 PI | 48.8 ± 9.09 | 13.3 ± 1.32 |
| Brain PI4,5P<sub>2</sub> | 11.7 ± 1.61 | 2.83 ± 1.36 |
| C8 PI3,4,5P<sub>3</sub> | 22.26 ± 1.26 | 1.58 ± 0.37 |

### PITPα/β-dependent PARP1-PIP_n_ complexes regulates PARP1 activity

Since PITP knockdown reduces the PARP1-PIP_n_ linkages in cells, we assessed whether PITP depletion affects PARP1 activity. PITP knockdown reduced PARylation levels in the nucleus of cisplatin-treated cells when detected with immunofluorescence (Fig. 5A, B). The loss of PARylation also correspond to the diminished γH2AX and these colocalized (Fig. 5B, C). Further, poly(ADP-ribose levels as detected by pADPr antibody immunoblotting were also significantly reduced in PITP knockout cells after cisplatin treatment, indicating that PITPs regulate PARP1 activity (Fig. 5D, E).

**Figure 5.**
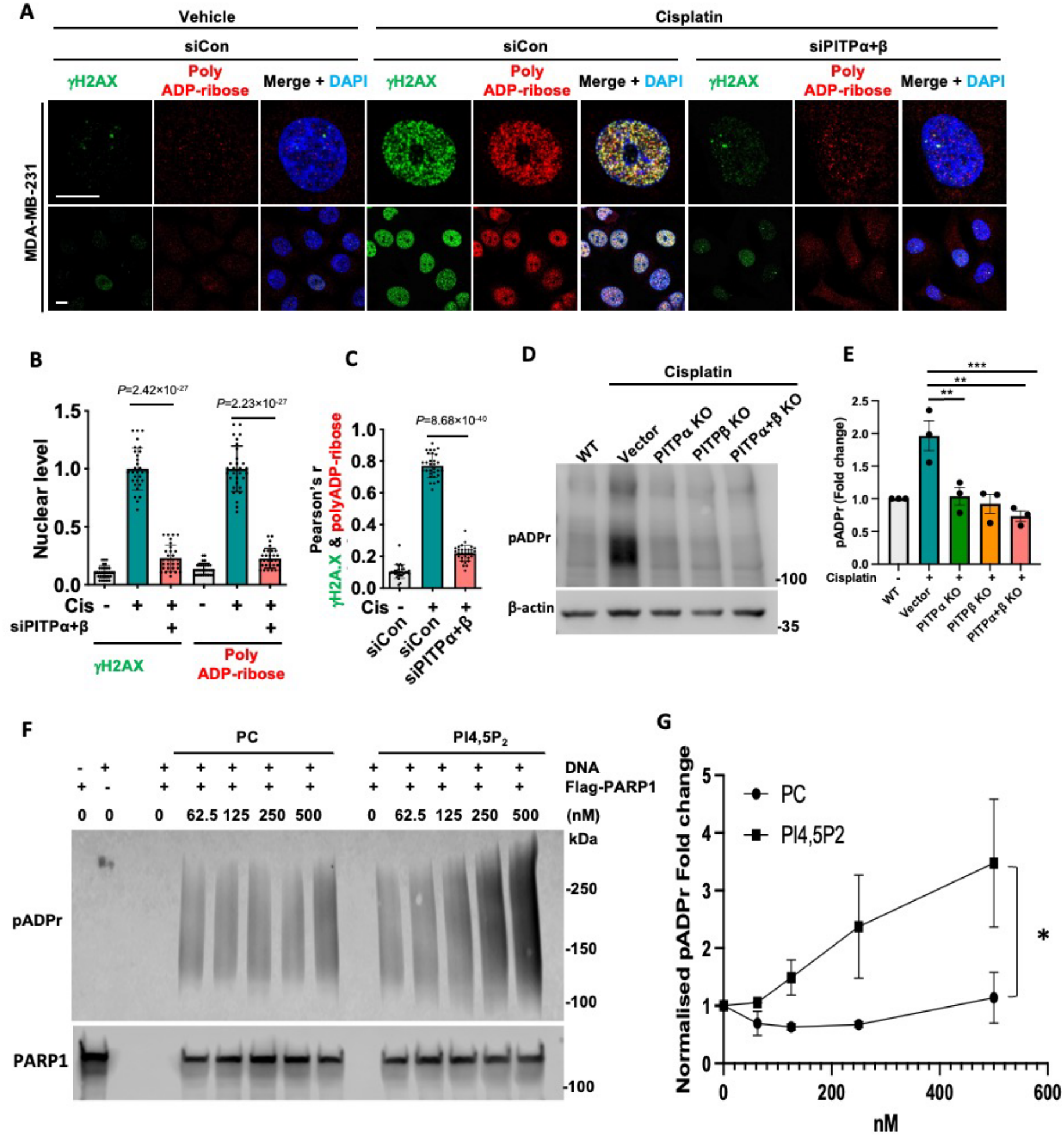
PITPα/β-dependent PARP1-PIP_n_ complexes facilitate PARP1 activity. A, B. MDA-MB-231 cells were transfected with control siRNA or siRNA against both PITPα and PITPβ. After 24 h, cells were treated with 30 µM cisplatin or vehicle for 24 h before being processed for IF staining against Mono/poly-ADPr and γH2AX. The nuclei were counterstained with DAPI (A). The nuclear Mono/poly-ADPr and γH2AX levels were quantified, and colocalization coefficients were analyzed by ImageJ (B). Pearson’s r of γH2A.X and polyADP-ribose IF staining (C). n=3, 15 cells from each independent experiment. D, E. MDA-MB-231 wild-type or PITPα/β knockout cells were treated with 30uM cisplatin for 24 h; whole-cell lysate was resolved by SDS-PAGE and transferred to a PVDF membrane. Mono/poly-ADPr levels were detected using a specific antibody in a representative blot from three independent experiments (D) and quantified with ImageJ in (E), with indicated *p*-values. F, G. PARP1 activity using FLAG-PARP1 (F, G) with the addition of increasing PI4,5P_2_ or PC was assessed by SDS-PAGE, followed by membrane transfer and incubation with pADPr antibody. Quantification was performed in ImageJ, and graphs were generated in GraphPad using data from three independent experiments.

As PIP_n_ isomers and PC bind PARP1 the impacts of these lipids on PARylation activity were quantified. The PARP1 activity in the presence of either PI4,5P_2_ or PC indicated that PI4,5P_2_ directly stimulated PARP1 activity but that PC did not (Fig. 5F-G). For this assay incubated increasing amounts of PI4,5P_2_, or other lipid, with a constant amount of PARP1, with DNA was used to assess PARP1 activity. Quantification of pADPr by western blotting revealed that the addition of PI4,5P_2_ but not PC increases mammalian expressed FLAG-PARP1 activity (Fig. 5F, G). In addition, other PIP_n_ isomers also stimulated PARP1 activity (supplementary Fig. 4A-J). The was also reproduced with E. coli expressed PARP1 and different PIP_n_ isomer stimulated PARP1 activity (supplementary Fig. 4A-J). These increases in PARP1 activity were dose dependent as lipid concentration and both PI and PI3,4,5P_3,_ stimulated PARP1 activity. As PARP1 regulates DNA damage signaling and repair by assembling and activating proteins complexes we assessed the impact of the PITPs on these functions.

### PITPα/β-dependent PARP1-PIP_n_ complexes facilitate DDR protein PARylation and DNA-PK signaling

Since PITP depletion reduces cellular PARP1 activity, we next investigated PARP1’s interaction with Ku80, one of its substrates upon DNA damage. For this Ku80 was immunoprecipitated and the content of PARP1 was detected by immunoblotting. The PITPα/β knockout decreased the cisplatin-induced association between PARP1 and Ku80 (Fig. 6A, and supplementary Fig. 5A). The Ku80 PARylation status was compared in cisplatin-treated PITPα/β single and double knockout cells compared to wild-type cells. IP of PARylated proteins showed decreased Ku80 and Ku70, after PITP knockout, indicating that PITPs facilitate PARP1 modification of Ku70/80 (Fig. 6B, C, D). PLA between Ku80 and PAR also supports the reduced PARylation of Ku80 in cisplatin-treated cells after PITPα/β knockdown (Fig. 6E, F). PARP1 PARylates Ku80 (35) and PARylation induces its retention on damaged DNA in *Dictyostelium discoideum* (53), and as the Ku70/80 complex helps in the loading of DNA-PKcs on damaged DNA (54). Therefore, we explored if the PITPs may impact the DNA-PKcs recruitment to Ku80. The immunoprecipitation of Ku80 showed a decreased interaction with DNA-PKcs in cisplatin-treated for PITPα, PITPβ and PITPα/β double knockout cells in comparison to wild-type cells (Fig. 6I, and supplementary Fig. 5B). PLA was used to further validate these results demonstrating that the interaction between Ku80 and DNA-PKcs was reduced upon PITPα/β knockdown (Fig. 6G, H). These results indicate that PITPs regulate DNA damage-induced PARylation of Ku70/80 by PARP1 and their subsequent association with DNA-PKcs. This suggests that the PIP_n_ linkage regulates the PARP1 and Ku70/80 interactions.

**Figure 6.**
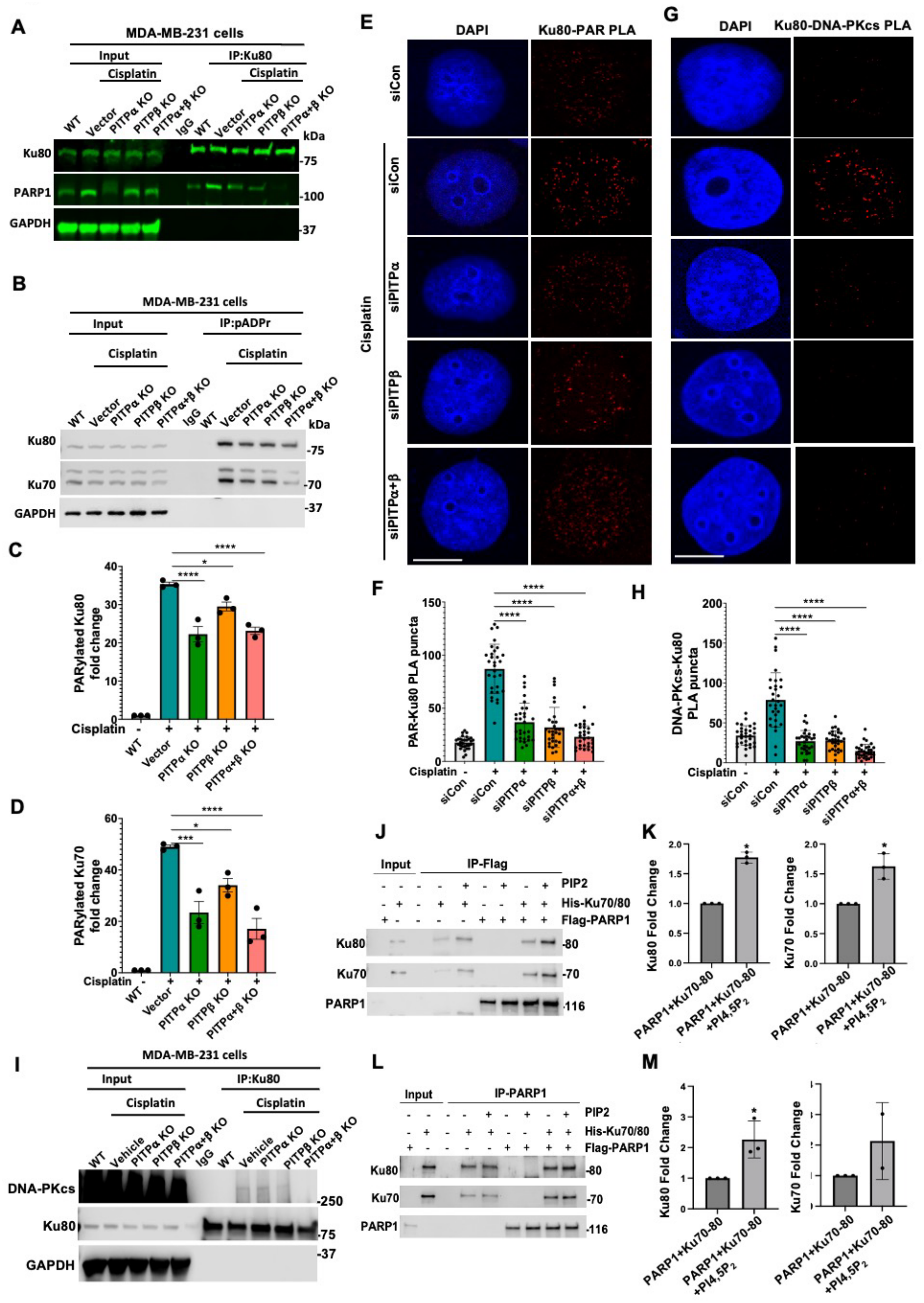
PITPα/β-dependent PARP1-PIP_n_ complexes facilitate DDR protein PARylation and DNA-PK signaling. A. Ku80 was immunoprecipitated and the interaction with PARP1 was analyzed by western blot. Endogenous Ku80 was immunoprecipitated from wild-type or PITP knockout MDA-MB-231 cells treated with vehicle or 30 μM cisplatin to check co-immunoprecipitation (co-IP) with PARP1. IP samples were adjusted to account for input levels of Ku80. B-D. PARylated proteins were immunoprecipitated and the PARylation of Ku70 and Ku80 was analyzed by western blot. Wild-type or PITP knockout MDA-MB-231 cells were treated with vehicle or 30 μM cisplatin for 24 h to check co-IP with Ku70 and Ku80 (B). Blots were quantified with ImageJ, and graphs for PARylated Ku80 fold change (C) and PARylated Ku70 fold change (D) are shown below. E, F. PLA of Ku80-pADPr in wild type or PITP knockdown MDA-MB-231 cells treated with vehicle or 30 µM cisplatin for 24 h. Nuclei were counterstained with DAPI. The nuclear Ku80-pADPr foci were quantified and represented in the bar graph (F). n=3, 30 cells from each independent experiment. G, H. PLA of Ku80-DNA-PKcs in wild type or PITP knockdown MDA-MB-231 cells treated with vehicle or 30 µM cisplatin for 24 h. Nuclei were counterstained with DAPI (G). The nuclear Ku80-DNA-PKcs foci were quantified and represented in the bar graph (H). n=3, 30 cells from each independent experiment. I. Ku80 was immunoprecipitated, and the interaction with DNA-PKcs was analyzed by western blot. Endogenous Ku80 was immunoprecipitated from wild-type or PITP knockout MDA-MB-231 cells treated with vehicle or 30 μM cisplatin to check interaction with DNA-PKcs. IP samples were adjusted to account for input levels of Ku80. J, K. *In vitro* interaction assay of purified Flag-PARP1 with His-Ku70/80. Recombinant purified Flag-PARP1 was incubated with His-Ku70/80 in the presence or absence of PI4,5P_2._ Flag was immunoprecipitated, and interaction with His-Ku70/80 was analyzed by western blot. Ku70/80 IP samples were adjusted based on input IPed PARP1. Blots were analyzed using ImageJ, and quantitation was presented in the graphs below (K). L, M. *In vitro* interaction assay of purified Flag-PARP1 with His-Ku70/80. Recombinant purified Flag-PARP1 was incubated with His-Ku70/80 in the presence or absence of PI4,5P_2._ PARP1 was immunoprecipitated, and interaction with His-Ku70/80 was analyzed by Western blot. Ku70/80 IP samples were adjusted based on input IPed PARP1. Blots were analyzed using ImageJ, and quantitation was presented in the graphs below (M).

The data indicate that PIP_n_-linked PARP1 has increased affinity for Ku70/80, resulting in higher levels of PARylated Ku70/80. Next, the impact of PI4,5P_2_ lipid on the PARP1-Ku70/80 interaction was quantified. For this PI4,5P_2_ was added to purified FLAG-PARP1 and the Ku70/80 complex in an *in vitro* pull-down assay to assess whether it would stimulate the Ku70/80 interaction with PARP1. FLAG-PARP1 was incubated with His-Ku70/80 and pulled down using an anti-FLAG antibody, followed by immunoblotting for Ku70 and Ku80. Ku70/80 was detected in the FLAG-PARP1 pull-down and the addition of PI4,5P_2_ increased the interaction between PARP1 and Ku70/80 (Fig. 6J, K). These results are consistent with the PARP1 IP, which showed an increased association of PARP1 with Ku70/80 upon PI4,5P_2_ reconstitution in the reaction (Fig. 6L, M). Additionally, we performed this assay with the addition of PI3,4,5P_3_ and observed increased pull-down of His-Ku70/80 in both FLAG pull-down (supplementary Fig. 5C, D, E) and PARP1 pull-down (supplementary Fig. 5F, G, H). These results indicate that nuclear PIP_n_s, generated by class I PITPs, directly facilitate PARP1 activity, its association with Ku70/80, and DNA-PK activation.

## Discussion

Here we reveal a role for class I PITPα/β in DNA damage response signaling, by initiating nuclear signaling by PIP_n_s that are linked to effector proteins including PARP1, Ku70/80, and DNA-PKcs (graphical abstract). Although emerging evidence has suggested the roles of nuclear PIP_n_ and specific PIP enzymes in DNA damage signaling, the initiation by PITP was not anticipated. PITP function in the cytoplasm is well understood; however, its function inside the nucleus is only now emerging.

Nuclear PIP_n_s become stably linked to many DNA damage-regulating proteins that are part of the emerging PIPylome and is regulated by PITPα/β (26). Since PI, the PIP_n_ precursor lipid, is synthesized in the endoplasmic reticulum, PI needs to be translocated to the nucleus, where it can be used to link to nuclear proteins such as PARP1 and others. The PLA data indicate that the PITPα/β and PARP1 interact largely in nuclei where the PARP1-PIP_n_ complexes are also concentrated, yet the compartments where PIPylation takes place is may occur in multiple locations. PITPα/β appear to be components that generate a PARP1-PI complex, which is then sequentially modified by PIP kinase and phosphatases into PARP1-PIP_n_s, to regulate the DNA damage response, yet the intermediate enzymes remain undefined (graphical abstract). Combined with the results, the impairment of PITPs causes the long comet tails encoding severe DNA damages, the generation of γH2AX, and downregulated PARylation, validating PITPs as key regulators in DNA damage response pathway. In general, the association between PITPα/β and PARP1 gives rise to the PIP_n_ linkage of PARP1 and represent a novel regulation pathway of PARP1 activity (graphical abstract). Moreover, previous PIPylome data suggests the involvement of numerous DNA damage repair signaling proteins stably associated with nuclear PI4,5P_2_ (4). Additionally, PITPα/β wild-type and knockout proteomics data from the same study suggest differential interactions among DNA damage regulator proteins, establishing the crucial role of PITPs in the DNA repair process. These proteomic data not only included DNA repair proteins of PARP1, Ku70/80, DNA-PKcs but also many others that are modified with the PIP_n_ linkage, highlighting the possibility that PITPα/β influences other biological pathways by initiating linked-PIP_n_s signaling on other protein targets (4).

All of the characterized PIPylated proteins also bind PIP_n_ lipid isomers suggesting that the linked PIP_n_ may internally/intramolecularly bind and regulate the PIP_n_ linked proteins (4, 10, 19, 27, 48, 50, 51). This is emphasized by the interaction of PIP_2_ with the CTD of p53 that regulates most p53 functions including stimulation of sHSP binding by ∼100-fold (52, 55, 56). PARP1 was shown to bind PI3,4,5P_3_ (38) and we show that it binds with high affinity with PI, PI4,5P_2_ and PI3,4,5P_3_. Most remarkable it binds both PC and PI with high affinity similar to the PITPs. The binding of PC and PI with PARP1 raises the functional possibility that PARP1 could have lipid transfer activity. As PC is uniquely synthesized in the nucleus by the Kennedy pathway and this pathway regulates multiple nuclear functions including DNA repair (57–59) it is possible that the PARP1-binding of PC maybe functionally important for its roles and remains to be defined. The kinases ATM, DNA-PKcs and ATR are all phosphatidylinositol 3-kinase-related kinase (PIKK) family members that more structurally resemble the PI 3-kinases than protein kinases, but they act as serine/threonine protein kinases without detectable activity toward PIP lipids (60). Yet, the data here, indicate that these kinases are in close proximity to PIPs that are linked to functional partners, raising the possibility that they could act on the PIP linked to these proteins. This emphasizes the need to understand how these proteins/enzymes are functionally modified by PIPylation and then further modified by PIP enzymes into a function network. These findings further contribute to the emerging “third messenger’’ pathway where the PITPs are upstream regulatory proteins in a PITP-PIP_n_-PARP1-Ku70/80-PIKK-DDR signaling nexus indicates an exciting new area of biology. Given the role of these PITPs in initiating nuclear PIP_n_ signaling, these findings point to the PITPα/β or lipid binding regions on PARP1 as potential therapeutic targets.

## Data availability

To allow others to replicate and build on this work, we will make all materials, data, and associated protocols available to readers in a public repository upon publication.

## Supplementary Data

This article contains supplementary data.

## Acknowledgements

We thank Lance Rodenkirch for technical support.

## Author Contribution

R.A.A., V. C. project direction, initiation and administration. P. A., M. C., N.C., R.A.A., V.L.C., W. P. methodology. P. A., M. C., N. C., X. C., C. S., M. C. investigation.

P.A., R.A.A., V.L.C. writing-original draft; P. A., M. C., N. C., M. C., W. P., R. A. A., V. L. C. writing-review and editing.

## Funding

This work was supported in part by a National Institutes of Health grant R35GM134955 (R. A. A.), R01CA286492 (R. A. A. & V. L. C.), Department of Defense Breast Cancer Research Program grants W81XWH-17-1-0258 (R. A. A.), W81XWH-17-1-0259 (V. L. C.), W81XWH-21-1-0129 (V. L. C.), HT9425-23-1-0553 (V. L. C.), and HT9425-23-1-0554 (R. A. A.), and a grant from the Breast Cancer Research Foundation (V. L. C.).

## Conflict of Interest

The authors declare that they have no conflict of interest with the contents of this article.

---

**Supplementary Fig. 1.**
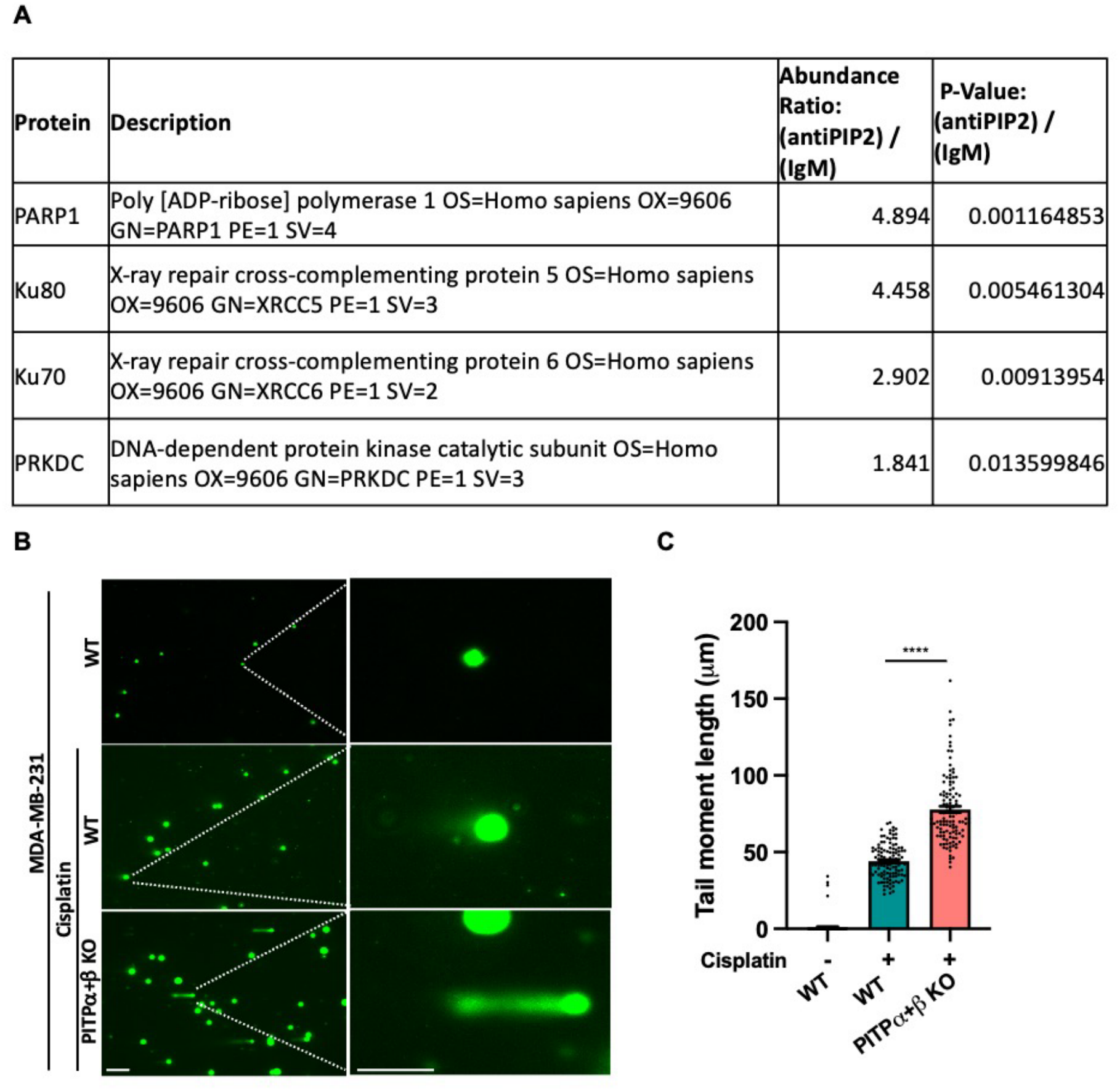
A. Table of significantly enriched DNA repair proteins in PIPylome from *Carrillo et al.*(*26*). B. Comet images of DNA detected by neutral single-cell gel electrophoresis at 24 h post 30 µM cisplatin treatment of MDA-MB-231 cells (B). Graph showing the tail length of a total of 100 individual comets from 3 independent experiments (C).

**Supplementary Fig. 2.**
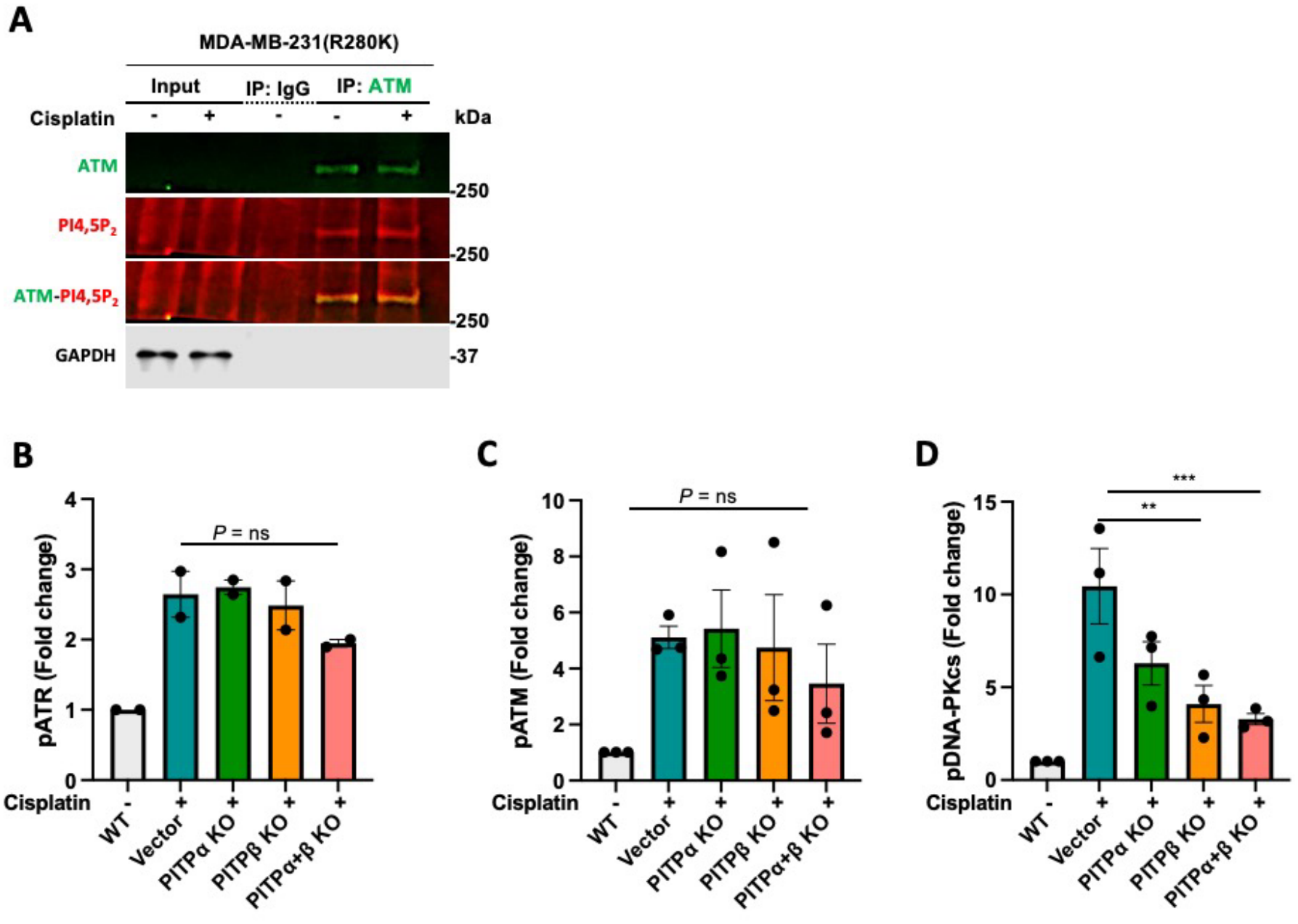
A. Endogenous ATM was IPed from MDA-MB-231 cells, and PI4,5P_2_ was detected by fluorescent IB. IgG was used as a negative control. Representative data from three independent experiments are shown. B, C, D. Quantitative graphs of pATR, pATM, and pDNA-PKcs from Fig. 2A with indicated *p*-values.

**Supplementary Fig. 3.**
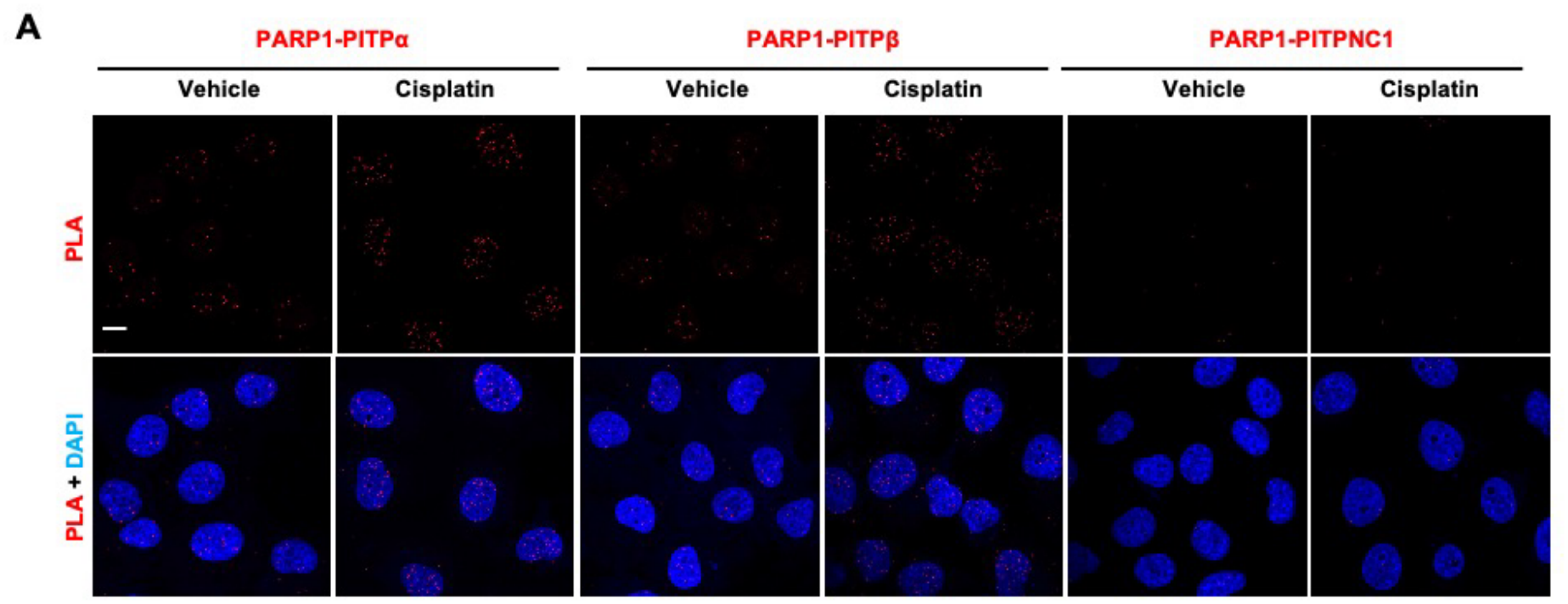
A. PLA of PARP1 with PITPα, PITPβ or PITPNC1 in MDA-MB-231 cells treated with vehicle or 30 µM cisplatin for 24 h. The nuclei were counterstained with DAPI. Zoomed-in images from Fig. 3C are shown here

**Supplementary Fig. 4.**
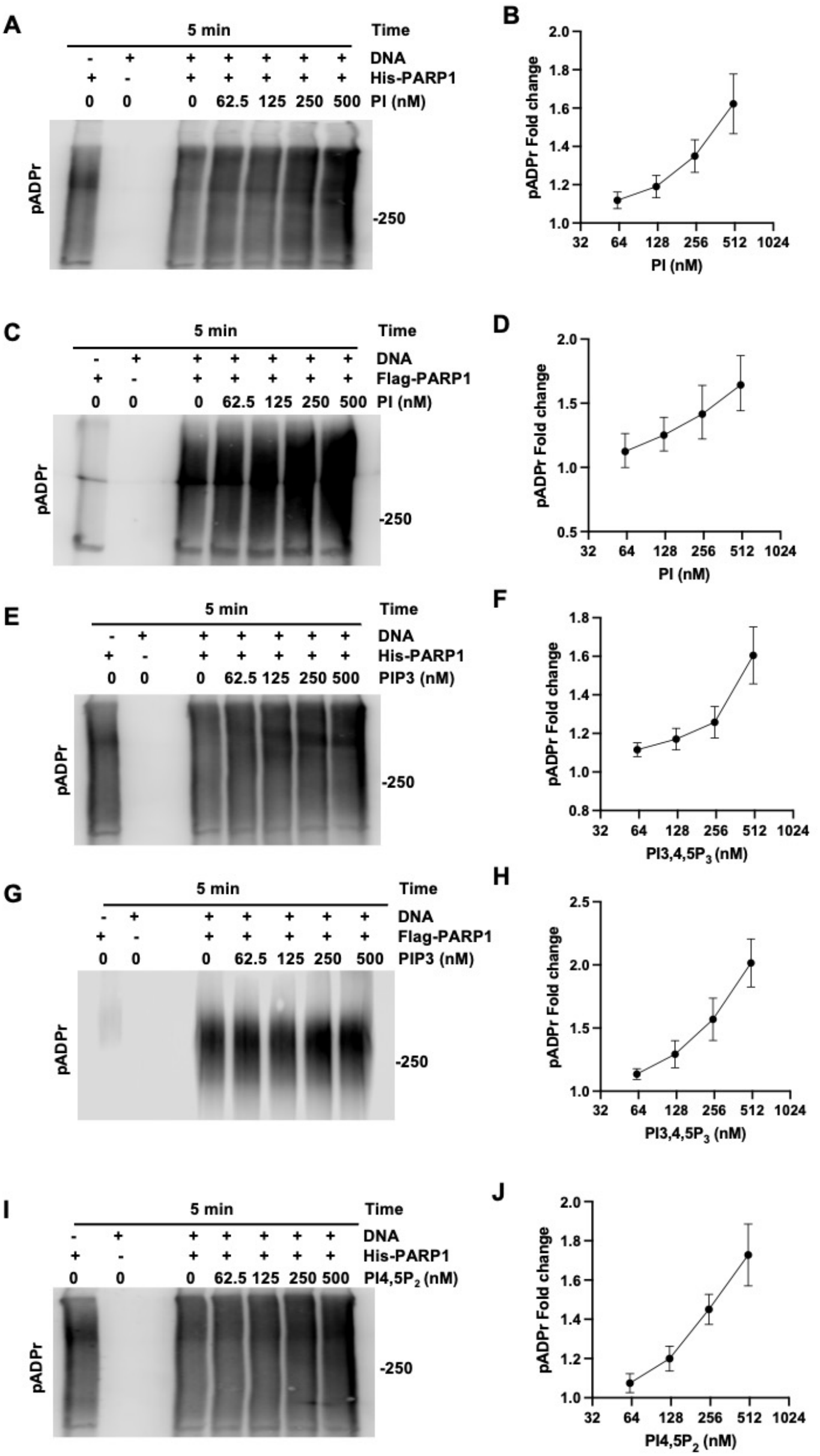
A-J. PARP1 activity using His-PARP1 with addition of PI, PI4,5P_2_, or PI3,4,5P_3_ (A, B, E, F, I, J) and Flag-PARP1 with addition of PI and PI3,4,5P_3_ (C, D, G, H); samples were resolved by SDS-PAGE followed by membrane transfer and incubation with pADPr antibody (A, C, E, G, I). Quantification was performed in ImageJ, and graphs were generated in GraphPad using data from three independent experiments (B, D, F, H, J).

**Supplementary Fig. 5.**
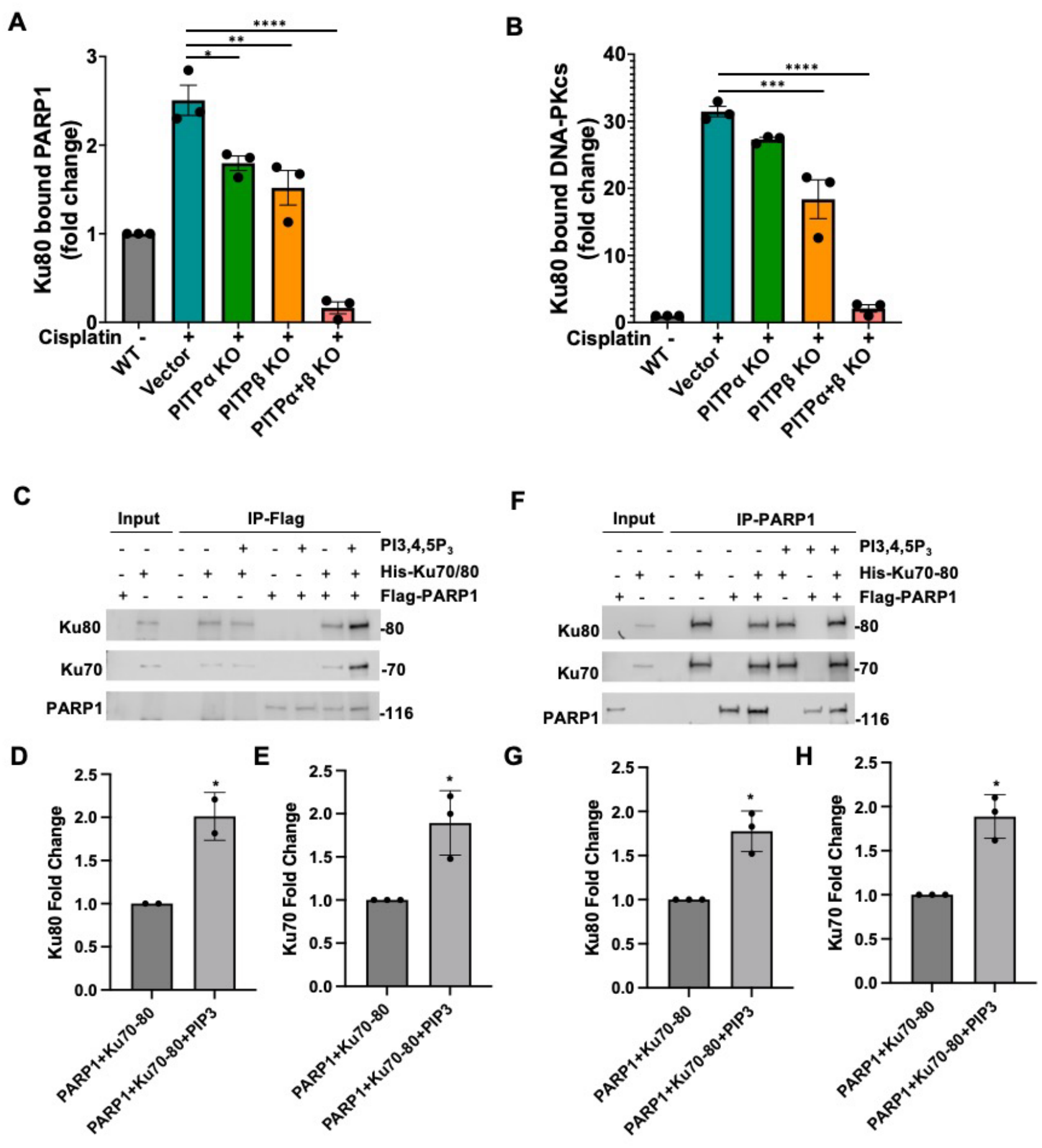
A-B. Ku80 bound PARP1 was quantified from Fig. 6A and quantification was represented in graph as mean ± s.d. of n=3 independent experiments (A) and Ku80 bound DNA-PKcs was quantified from Fig. 6I and quantification was represented in graph as mean ± s.d. of n=3 independent experiments (B). C-E. *In vitro* interaction assay of purified Flag-PARP1 with His-Ku70/80. Recombinant purified Flag-PARP1 was incubated with His-Ku70/80 in the presence or absence of PI3,4,5P_3._ Flag was immunoprecipitated, and interaction with His-Ku70/80 was analyzed by western blot (C). Ku70/80 IP samples were adjusted based on input IPed PARP1. Blots were analyzed using ImageJ, and quantitation was presented in graphs below (D, E). F-H. *In vitro* interaction assay of purified Flag-PARP1 with His-Ku70/80. Recombinant purified Flag-PARP1 was incubated with His-Ku70/80 in the presence or absence of PI3,4,5P_3._ PARP1 was immunoprecipitated, and interaction with His-Ku70/80 was analyzed by western blot (F). Ku70/80 IP samples were adjusted based on input IPed PARP1. Blots were analyzed using ImageJ, and quantitation was presented in graphs below (G, H).

## Notes

### Competing Interest Statement

The authors have declared no competing interest.

### Summary of Updates

Figure 5 revised; supplementary figure is updated. Text is revised accordingly

